# Examination of trade-offs in water balance physiology of insecticide-resistant mosquitoes with heat and salinity stressors

**DOI:** 10.64898/2026.12.12.773565

**Authors:** Elissa Khodikian, Samuel O. Darkwah, Andrea Durant

## Abstract

Pyrethroids are a class of insecticides that kill insects and are used ubiquitously and intensively in vector control due to high mosquito disease burdens. This has led to pyrethroid resistance via mutations in pyrethroid binding sites of voltage-gated sodium channels (or knockdown resistance), as well as through metabolic resistance pathways (via enzymatic detoxification) pose unique energetic constraints on the mosquitoes’ physiology. This study examines the implications of insecticide resistance for water balance, in the context of environmental salinity and temperature stress. The aquatic larvae of the prominent disease-vector mosquito, *Aedes aegypti*, have populations that develop in reservoirs frequently inundated with seawater, in regions that are experiencing rapid climate warming. We ask if insecticide resistance via dual knockdown and metabolic resistance pathways is associated with adjustments to systemic water balance and mediated by the renal Malpighian tubules which produce a primary urine. To test this, larvae of *Aedes aegypti* from three different populations—Rockefeller (ROCK, pyrethroid-susceptible), CKR (pyrethroid-resistant, congenic to ROCK), and Puerto Rico (PR, pyrethroid-resistant), were reared in freshwater and brackish water (10 parts per thousand sea salts) at 24°C and 30°C. Systemic water and ion levels were measured alongside Malpighian tubule fluid secretion rates and ionic composition of the primary urine. We find that the pyrethroid-resistant CKR strain is fundamentally more dehydrated than the congenic pyrethroid-susceptible ROCK strain (92% vs 86% total body water, respectively), and this finding was exacerbated in the resistant PR strain (69% total body water). Broadly, larvae of the pyrethroid-resistant strains exhibit shifts in hemolymph ion levels (sodium, Na^+,^ and potassium, K^+^) and total body water with salinity and heat stress which are not observed in the pyrethroid-susceptible ROCK strain, and these shifts are generally not explained by renal tubule fluid secretion rates or urine composition. One intriguing finding is the consistent adjustment to hemolymph K^+^ levels for all strains upon thermal and/or salt stress, which we speculate is associated with shifts in transmembrane potentials that, among many things, are at the root of transepithelial ion and water flux and systemic water balance. Importantly, we also observe significant inter-strain differences in common pyrethroid-susceptible laboratory populations other than ROCK; larvae of the Liverpool (LVP) strain retain 86% of their mass as water. Furthermore, the pyrethroid-susceptible ROCK strain is generally more tolerant to salinity than LVP larvae. Overall, our findings highlight that the physiological mechanisms of larvae in coping with osmotic disturbances from salinity and thermal stressors cannot be inferred from merely a single mosquito strain or insecticide-resistance status.

## Introduction

Vector-borne diseases impact 700 million people each year (Jackson, 2025) and lead to more than 700,000 deaths annually (WHO, 2024). Global mitigation efforts rely on the use of chemical insecticides to kill and deter vectors, although the widespread use has contributed to the evolution of insecticide resistance in major vector species like the yellow fever mosquito, *Aedes aegypti* (Moyes et al., 2017; van den Berg et al., 2021). In addition to these insecticide-related selection pressures, the aquatic larvae of mosquitoes develop in stagnant waters that are becoming hotter, more saline, and extensively treated with larvicides—simultaneously—in urban systems (Ramasamy and Surendran, 2012). Prominent mosquito vectors of arboviruses with notably obligate freshwater larvae, can complete larval development in collections of brackish water near human settlements (Ramasamy et al., 2011; Tene Fossog et al., 2015). This is hypothesized to be an adaptive response to evade insecticide control measures exclusive to freshwater habitats (Ramasamy et al., 2011). Whether from coastal seawater intrusion due to climate change-mediated sea-level rise, human changes in land use, or anthropogenic salt pollution, the capability of mosquito larvae to develop in freshwater prone to contamination by salts may confer a fitness advantage during periods of thermal stress (Ramasamy and Surendran, 2012). This is not unexpected, since there are numerous examples of adaptive cross-stress tolerance mechanisms that manifest as increased fitness for many aquatic animals that contend with combined thermal and salinity stressors (Denny and Dowd, 2022; Farias et al., 2024; Barany et al., 2026) Further, cross-tolerance between heat and insecticides, driving greater mosquito survival and enhanced performance, is somewhat well established (Mack and Attardo, 2024; Patil et al., 1996). What remains lacking is mechanistic insight into the causes and consequences of physiological adjustments by mosquitoes in a multi-stressor context. Here, we explore the fitness costs, or benefits, of insecticide resistance in the *Aedes aegypti* mosquito when larvae contend with heat and salinity stresses, and their interactions. We specifically test whether physiological endpoints underlying systemic water balance are perturbed in insecticide-resistant *Ae. aegypti* larvae when challenged with this triad of stressors, as expected from trade-off theory.

Among the chemical insecticides used in mosquito control, pyrethroids are widely employed because of their ease of application, low cost, high efficacy, and relatively low mammalian toxicity (van den Berg et al., 2021). However, the widespread use and repeated exposure to these insecticides has imposed strong selection pressures, resulting in the evolution of resistance within mosquito populations, such as *Aedes aegypti* mosquitoes, which are vectors for viruses like dengue and yellow fever (Moyes et al., 2017; Asgarian et al., 2023; Carrera et al., 2024; Collins et al., 2025; Djiappi-Tchamen et al., 2026). Pyrethroids act on voltage-gated sodium channels (VGSCs), disrupting normal channel gating and neuronal excitability, ultimately causing paralysis and death (Black et al., 2021). Two primary mechanisms underlying pyrethroid resistance in *Aedes aegypti* are target-site resistance and metabolic resistance. Target-site resistance is mediated by mutations in the voltage-gated sodium channel genes or commonly referred to as knockdown resistance (*kdr*) mutations, which reduce channel sensitivity (Du et al., 2016; Bowman et al., 2018). Alternatively, metabolic resistance arises through increased metabolism of insecticides via the increased expression or activity of cytochrome P450s (CYPs), leading to the breakdown and subsequent excretion of insecticides (Scott, 1999; Riveron et al., 2013; Li et al., 2015). These resistance mechanisms may occur independently or in combination within mosquito populations, contributing to varying levels of insecticide resistance (Wang et al., 2020; Rahman et al., 2021; Chamnanya et al., 2025; Zuo et al., 2025; Al Nazawi et al., 2017; Yang et al., 2021; Gong et al., 2022; Derilus et al., 2023; Barrera-Illanes et al., 2024). Because these mechanisms involve alterations to neural and metabolic processes, their physiological consequences may extend beyond protection against insecticides. This work offers just a glimpse into two of these mechanisms, namely a *kdr* mutation and dual mutation with overexpression of P450 genes.

Resistance associated alterations in neural and metabolic processes may influence other biological functions through pleiotropic effects and resource allocation trade-offs. Both *kdr* mutations and CYP-mediated resistance have been associated with fitness costs in *Ae. aegypti,* through their effects on life-history traits may differ (Smith et al., 2021). Enhanced enzyme activities and expression in mosquitoes with metabolic resistance (e.g., CYP450 enzymes) are correlated with resource-based costs to larval growth and development (Rivero et al., 2011; David et al., 2018; Preet and Sneha, 2018; Dortey et al., 2025; Muñoz et al., 2026). The physiological consequences of insecticide resistance may therefore depend on the environmental conditions that mosquitoes encounter. One of the physiological processes of particular relevance to aquatic mosquito larvae is the maintenance of water and ion homeostasis, which relies on energy-dependent ion transport mechanisms. Water balance is a fundamental homeostatic program, requiring a significant proportion of an animal’s energy budget and maintenance by complex osmoregulatory pathways. The metabolic costs of these vital processes are likely expensive; convincing estimates for aquatic animals come from freshwater and marine teleost fish and range between a few percent and >30% of standard metabolic rates (Ern et al., 2014; Little et al., 2023). Accordingly, classic osmoregulatory pathways are intricately interconnected with metabolic pathways for energy assimilation and utilization in insects to maintain homeostasis. For example, systemic water homeostasis requires network integration in relation to meal size, nutrient absorption in part by modulation of gut motility, and metabolic water production during water deprivation; diuretic and antidiuretic signals have been co-opted as neuromodulators of these important aspects of metabolism and behavior (Koyama et al., 2023). It is for these reasons that we homed in on the mosquito osmoregulatory system to understand the consequences of insecticide resistance in combating osmotic perturbation exacerbated by temperature and salinity stresses that each require a significant proportion of a larva’s energy budget.

The aquatic larvae of mosquitoes osmoregulate and ion-regulate to achieve hydromineral balance. In their dilute freshwater reservoirs, larvae continually combat passive ion loss to the environment by actively absorbing ions in waters more dilute than their hemolymph (Wigglesworth, 1933, 1938; Ramsay, 1950; Stobbart, 1959; Bradley, 1987; Clements, 1992; Donini and O’Donnell, 2005; Patrick et al., 2006). Through continual eating and drinking, *Aedes aegypti* larvae osmotically gain water across the midgut via the active uptake of nutrients and ions, and this causes a dilution in body fluids (Bradley, 1987). Ionic and osmotic balance is quickly restored by the renal and excretory systems, including the renal Malpighian tubules (MT), rectum, and anal papillae (Bradley, 1987; Clements, 1992). The blind-ended MT actively secrete ions, driving water flux to produce a primary urine that is iso-osmotic to the hemolymph (Piermarini, 2016). It is via the function of the MT that water balance is achieved. However, this urine must then be modified— specifically, diluted—so as not to deplete the animal of valuable ions. As the primary urine traverses the lumen of the rectum, ions are actively reabsorbed from the primary urine and back into the hemolymph. Water remains in the highly water-impermeable rectal lumen. Thus, while water balance is achieved by the production of a hypoosmotic urine, ionic (salt) balance is achieved by the active re-uptake of ions across the rectal epithelium and the external anal papillae (Wigglesworth, 1933; Stobbart, 1959; Bradley, 1987). This highly efficient system is well-suited for freshwater environments, and *Aedes aegypti* larvae are unable to survive or develop in media more concentrated than their normal hemolymph concentration (∼350 mOsm) (Clements, 1992). Increasing environmental salinity alters the osmotic gradient between the hemolymph and the surrounding medium, necessitating physiological adjustments in ion and water transport. Also, changes in environmental salinity have been shown to alter hemolymph ion concentrations, ion transport kinetics, and the expression of water transport proteins in larval *Ae. aegypti* (Donini et al., 2007; Misyura et al., 2020). Temperature may further influence these regulatory processes through its effects on metabolism and epithelial transport. The coordinated function of these osmoregulatory organs is therefore important for maintaining systemic water and ion homeostasis under changing environmental conditions.

Here, we explore how abiotic stressors (thermal and salinity) may impact systemic solute and water balance in insecticide-resistant strains. It has previously been demonstrated that the temperature and salinity of larval *Aedes aegypti* rearing water have significant effects on larval survival and adult water reserves, and these effects differ between pyrethroid-susceptible and pyrethroid-resistant strains (Amer et al., 2021). Therefore, we ask whether a consequence of insecticide resistance is an adjustment to systemic water balance mediated in large part by osmoregulatory pathways governed by the renal Malpighian tubules. To test this, *Aedes aegypti* larvae from three different populations— Rockefeller (ROCK), a pyrethroid-susceptible strain, and two pyrethroid-resistant populations, CYP+KDR:ROCK (CKR, congenic to ROCK) and Puerto Rico (PR) with both *kdr* mutation and increased CYP450 activity (Estep et al., 2017; Smith et al., 2018) —were used in this study. Another common pyrethroid-susceptible laboratory strain, Liverpool (LVP), to quantify pyrethroid-susceptible inter-laboratory-strain variability in basic endpoints to systemic water balance. Larvae were hatched and reared in freshwater and brackish water (30% seawater) at 24 and 30°C. Total water body content, hemolymph Na^+^ and K^+^ concentration, and the secretion rates and ionic composition of primary urine from the renal Malpighian tubules were determined. We found that resistant larvae display broad changes to water balance under salinity and heat stress, with trade-offs in ion and water balance.

## Methods

### Rearing of mosquito larvae

Three strains of *Aedes aegypti* were the focus of this study. This includes the pyrethroid-susceptible strain, Rockefeller (ROCK), and two pyrethroid-resistant strains, CYP+KDR:ROCK (CKR) and Puerto Rico (PR). The ROCK strain was obtained from a colony maintained by J. Riffell at the University of Washington (Seattle, WA, USA). The CKR (NR-59592) and the PR (NR-48830) strains were obtained from BEI resources. The permethrin-resistant CKR strain is congenic to the susceptible ROCK strain, allowing us to examine effects specific to insecticide-resistance traits while controlling for genetic background. Resistance in the CKR strain is mediated by both knockdown resistance (*kdr*) via S989P and V1016G mutations in the voltage-gated sodium channel (VGSC), and cytochrome P450 (CYP)-mediated resistance. Resistance-associated alleles were introgressed from the Singapore (SP) strain into the ROCK genetic background (Kasai et al., 2014; Smith et al., 2018; Sun et al., 2021). The PR strain originated from a field population collected in San Juan, Puerto Rico, and was subsequently established as a laboratory colony. Pyrethroid resistance in this strain has been associated with *kdr* mutations in the VGSC(V1016I and F1534C) and enhanced CYP-mediated detoxification, including increased expression of multiple cytochrome P450 genes (Estep et al., 2017). An additional pyrethroid-susceptible laboratory population, the Liverpool (LVP) strain of *Aedes aegypti* (obtained from a laboratory colony, A. Durant University of Washington), was included in our experimental framework to quantify inter-strain variation of pyrethroid-susceptible laboratory populations in physiological endpoints measured in this study (see Supplemental Methods).

Routine colony maintenance conditions consisted of dechlorinated municipal tap water from Seattle, WA, USA, at 24°C and 0 parts per thousand (ppt) salinity, guiding our control treatment. Eggs were hatched, and larvae were reared in their respective treatment conditions. Treatments consisted of freshwater (dechlorinated Seattle tap water) or 30% seawater (dechlorinated Seattle tap water supplemented 10g/L, or 10 ppt, Instant Ocean Sea Salts) at 24°C and 30°C, set to a 12:12 L:D cycle. Salinity was monitored daily using a salinity meter (HI98319, Hanna), with rearing water adjusted to restore the set points during any deviations. Larval densities were kept consistent across treatments with approximately 30 larvae per 500ml of respective treatment water. Every two days the rearing water was replaced, and larvae were fed a solution of dried beef liver powder (CurEase, Amazon, USA) and yeast extract powder (Shanghai Yuantide Bio-tech Ltd., Amazon, USA) dissolved in MilliQ water.

### Measurements of wet and dry weight

Fourth instar larvae were removed from their experimental media and gently blotted dry with a Kimwipe. Larvae were carefully transferred to pre-weighed 0.2mL microtubes. Larval body weight was recorded (to the nearest 100^th^ microgram, μg) using an AG104 Analytical Balance (Mettler Toledo, Greifensee, Switzerland). Larvae were then placed in a 60°C oven for 12 hours after which tubes were re-weighed, and dry mass was determined. One tube per treatment was weighed and incubated with the samples to address possible changes, though all controls remained unchanged.

### Construction of ion-selective micro-electrodes

Ion-selective micro-electrodes (ISMEs) were constructed using well-established protocols (Donini and O’Donnell, 2005). The Na^+^ ISME was constructed using the Sodium ionophore X (Sigma-Aldrich, cat #71747) and 100mM of NaCl as backfill, with calibrations using 30mM and 300mM NaCl. The K^+^ ISME was constructed using the Potassium ionophore I - cocktail B (Sigma-Aldrich, cat #99373) and 100mM of KCl backfill, with calibrations using 2mM and 20mM KCl. Slopes for a 10-fold change in ion concentrations were as follows [mean ± S.E.M. (N)]: Na^+^, 55.4 ± 0.58 mV (33); K^+^, 54.9 ± 1.2 mV (31). Voltages were recorded using an AD Instruments setup (AD Instruments Inc., Colorado Springs, CO, USA) with an FE165 pH Amp connected to a PowerLab 8/30 and analyzed in LabChart 7 software v7.3.8.

### Measurements of hemolymph Na^+^ and K^+^ activities

Fourth-instar larvae were removed from their experimental rearing media, rinsed briefly with distilled water to remove external ions, blotted dry with a Kimwipe, and added to hydrated paraffin oil. Hemolymph was collected by making a small tear in the cuticle using forceps to allow for the collection of 1μL of hemolymph following established procedure (Donini and O’Donnell, 2005; Donini et al., 2006; Nguyen and Donini, 2010; Durant and Donini, 2018, 2019). Sodium (Na^+^) and potassium (K^+^) hemolymph ion activities were measured under paraffin oil using ion-selective microelectrodes (ISMEs) following a standard procedure (Donini and O’Donnell, 2005; Donini et al., 2006; Nguyen and Donini, 2010).

### Ramsay fluid secretion assay of larval Malpighian tubules

The renal Malpighian tubules of fourth instar larvae were dissected in *Aedes aegypti* physiological saline adjusted to pH 7.2 containing (in mmol L^-1^): 60 NaCl, 3 KCl, 5 NaHCO_3_, 0.6 MgSO_4_, 5 CaCl_2_, 25 HEPES, 10 Glucose, 5 Succinic acid, 5 Malic acid, 10 Citric acid tri-sodium salt, 3.37 L-arginine, 14.4 L-leucine, 8.74 L-histidine, 9.1 L-glutamine, and 5 L-proline (Clark and Bradley, 1996). Tubules were transferred to 15μL individual saline droplets suspended in hydrated paraffin oil, with the proximal end wrapped around a minuten pin using a thin silver wire attached to a handle. Approximately one-third of the distal portion of each tubule was bathed in saline. The secreted primary urine was collected from the tip of the pin after 60 minutes of incubation at room temperature. The secretion rate was determined using a stage micrometer to measure the diameter of the droplet and calculate the volume of the droplet (V=4/3πr^3^), with the volume of the secreted droplet then divided by the incubation time (in nL/min). Concentrations of Na^+^ and K^+^ in the secreted urine droplets were measured using ion-selective microelectrodes (ISMEs, described above). Transport rates for Na^+^ and K^+^ were calculated by multiplying the secretion rate by the concentration of the ion in the primary urine. Values plotted indicate ∼2 to 5 tubules averaged per larva.

### Statistical analysis

All analyses were performed in R (v. 4.5.1) separately for each strain (ROCK, CKR, PR). Linear regression was used to quantify the effects of treatment (heat and salinity stress) on dry mass of pyrethroid-susceptible (ROCK) and pyrethroid-resistant (CKR; PR) larvae. Log-transformed dry weight served as the response, with log-transformed wet weight, treatment, and their interaction as predictor variables. Models were fitted in R using the *lm* function. Statistical outputs are presented in Table S1.

The remaining analyses (hemolymph ion concentrations, tubule secretion rates, ion concentrations, and transport rates) were analyzed using a two-way ANOVA as specified in corresponding figure captions. All analyses were performed separately for each strain (ROCK, CKR, PR). Model assumptions were evaluated with normality assessed using a Shapiro-Wilk test and homogeneity assessed using Levene’s test. When assumptions were violated, log-transformations were applied. A two-way ANOVA was used when assumptions were satisfied. When no transformation met both assumptions, data were analyzed using a non-parametric method that allows for the testing of interactions: the Aligned Rank Transformation (ART) ANOVA (Wobbrock et al., 2011). Post-hoc pairwise comparisons among treatments were performed using Tukey-adjusted estimated marginal means (*emmeans*) for the ANOVAs, and ART-C contrasts with Tukey adjustment for ART models (Elkin et al., 2021). Results are presented as untransformed data. All statistical outputs are presented in Tables S2-8.

## Results

### Systemic water balance

To demonstrate the impacts of temperature and salinity on systemic water balance for the different resistant and susceptible mosquito strains, we modeled the variation in dry weight of larval tissues that is accounted for by whole larval wet weights. The mass deficit between larval wet weight and dry weight is, therefore, total water content. For all strains, larval dry weight (mg dry tissue) is positively correlated with larval wet weight (mg of whole larvae) (Figure 1). For the pyrethroid-susceptible ROCK strain, 58.45% of the variation in larval dry weight is explained by larval wet weight, treatment, and their interaction (R^2^ = 0.5845, R^2^ adj. = 0.4523; F_7,22_ = 4.422, p = 0.00336) (Figure 1a). The model intercept (-2.55) is the predicted log dry weight with a larval weight of 1mg at the control treatment (24°C, 0 ppt), which corresponds to a dry weight of 0.08mg, or a total body water content of ∼92%. Salinity and temperature treatments did not affect larval dry weight of the pyrethroid-susceptible ROCK larvae (all treatment groups, p > 0.05), and the interaction of wet weight and treatment was not significant (all treatment groups, p > 0.05).

**Figure 1.**
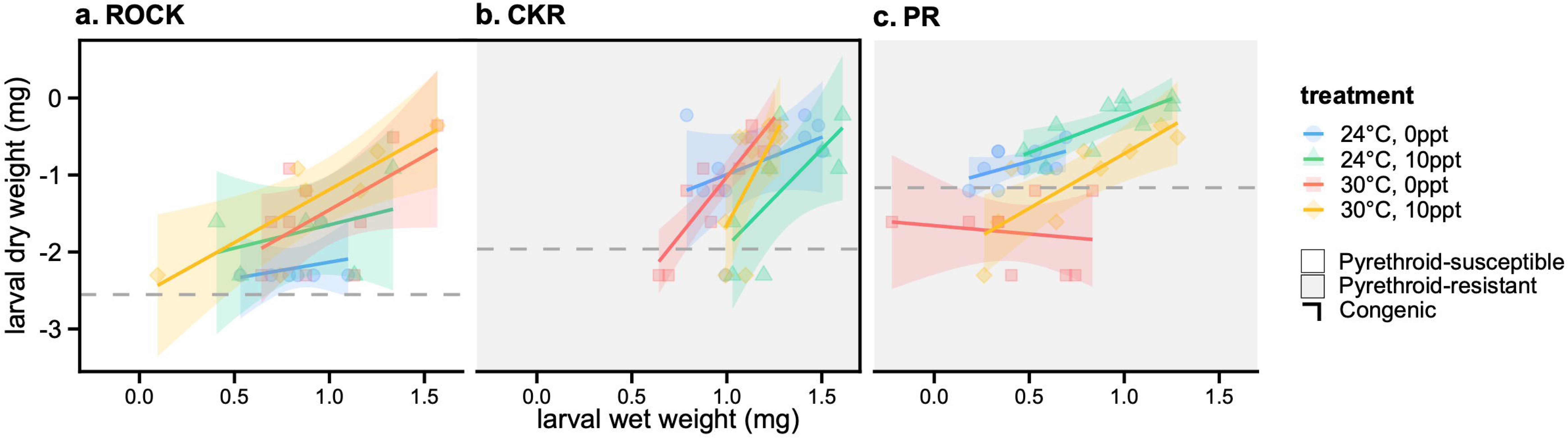
The relationship between larval wet weight versus larval dry weight of *Aedes aegypti* from a pyrethroid-susceptible population (ROCK; white panel) and two pyrethroid-resistant populations (CKR congenic to ROCK and PR; grey panels) and the influence of thermal and salinity stress. Fourth instar larvae were reared in two temperature setpoints (24 and 30°C) and two salinity treatments (freshwater, 0 parts per thousand (ppt) and brackish water, 10 ppt). Individual data points are superimposed along fitted linear model regressions (n = 7 - 10).

For pyrethroid-resistant CKR (congenic to ROCK), 52.18% of the variation in larval dry weight is explained by larval wet weight, treatment, and their interaction (R^2^ = 0.5218, R^2^ adj. = 0.4172; F_7,32_ = 4.988, p = 0.0007) (Figure 1b). The model intercept (-1.96) is the predicted log dry weight with a larval weight of 1mg at the control treatment (24°C, 0 ppt), which corresponds to a dry weight of 0.14mg, or a total body water content of ∼86%. The combination of heat and salinity stress (30°C, 10 ppt) has differential effects on larval body water content and tissue mass depending on the size of the larvae. Specifically, larval dry weight was lower, and total body water content was greater for smaller larvae (lower wet weights), with increases in larval dry weight and lower total body water for larger larvae (higher wet weights).

For pyrethroid-resistant PR, 79.4% of the variation in larval dry weight is explained by larval wet weight, treatment, and their interaction (R^2^ = 0.7944, R^2^ adj. = 0.7464; F_7,30_ = 16.56, p < 0.001) (Figure 1c). The model intercept (-1.16) is the predicted log dry weight with a larval weight of 1mg at the control treatment (24°C, 0 ppt), which corresponds to a dry weight of 0.31mg, or a total body water content of ∼69%. With the combination of heat and salinity stress (30°C, 10 ppt), the intercept was significantly lower than that of the reference (-0.98, p = 0.020), corresponding to a lower predicted dry weight. The interaction of wet weight and treatment did not affect dry weight in all treatments (p > 0.05).

For the pyrethroid-susceptible LVP strain, 46.71% of the variation in larval dry weight is explained by larval wet weight, treatment, and their interaction (R^2^ = 0. 4671, R^2^ adj. = 0. 329; F_7,27_ = 3.381, p = 0.010) (Fig. S1a). The model intercept (-1.97) is the predicted log dry weight with a larval weight of 1mg at the control treatment (24°C, 0 ppt), which corresponds to a dry weight of 0.14mg, or a total body water content of ∼86%. With heat stress (30°C, 0 ppt), the intercept was significantly greater than that of the reference (1.72, p = 0.026), corresponding to a higher predicted dry weight, and therefore lower body water content. The interaction of wet weight and treatment did not affect dry weight (p > 0.05).

### Hemolymph ion concentrations

Hemolymph sodium ion (Na^+^) levels are regulated at a constant level across all temperature and salinity setpoints for the pyrethroid-susceptible ROCK population (Figure 2a; p > 0.05). The ROCK-congenic pyrethroid-resistant CKR population has significantly lower hemolymph sodium ion levels when reared at 30°C, 10 ppt, compared to larvae reared at 24°C, 10 ppt (p = 0.0124) and 30°C, 0 ppt (p = 0.0172), though this was not significant compared to the 24°C, 0 ppt control group (Figure 2b; p > 0.05). Larvae of the pyrethroid-resistant PR population have significantly higher Na^+^ levels at 30°C, 0 ppt and 30°C, 10 ppt (p = 0.0212); these were not significantly different from the 24°C treatments, 0 ppt and 10 ppt (Figure 2c; p > 0.05).

**Figure 2.**
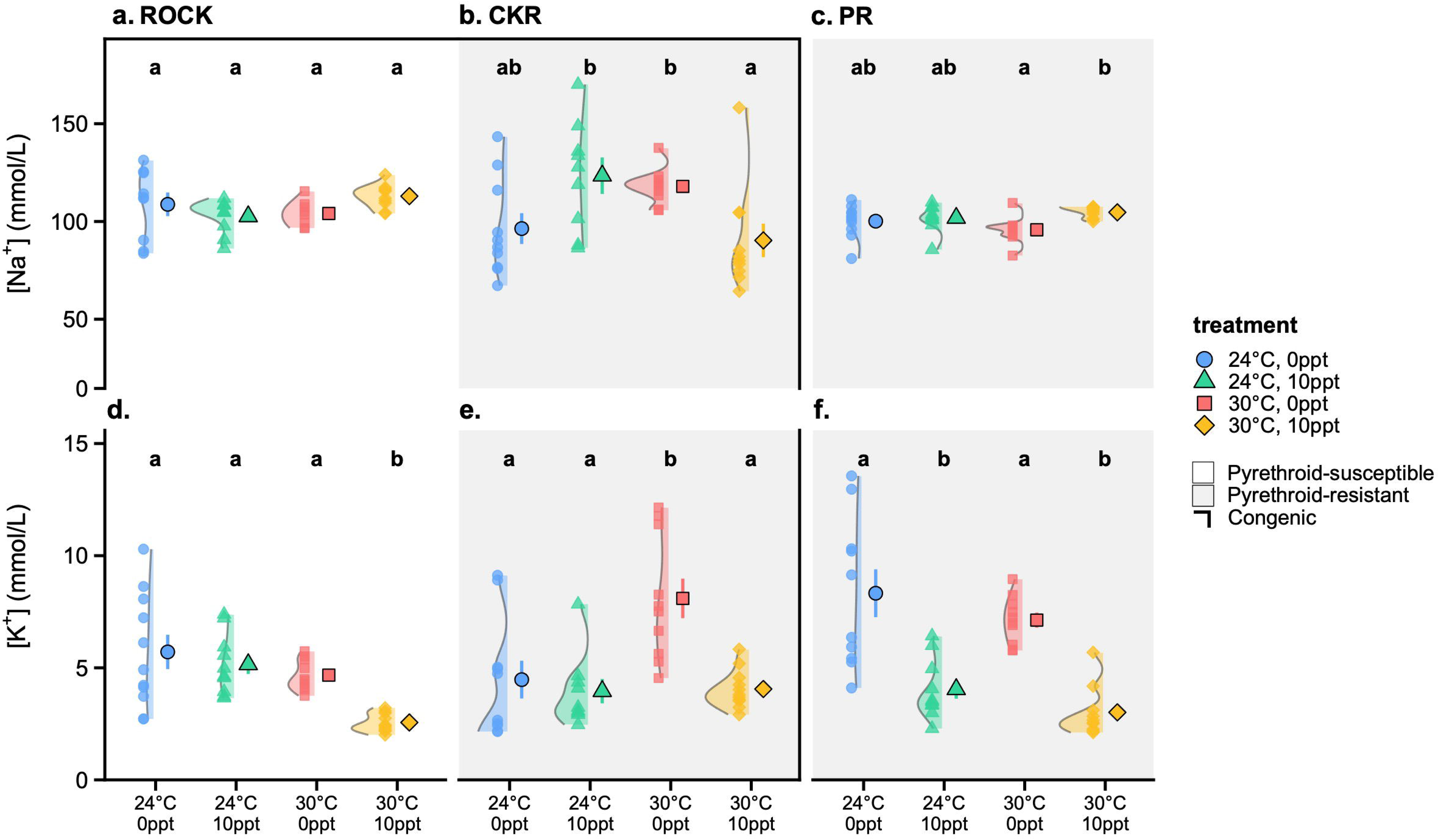
Hemolymph ion concentrations of *Aedes aegypti* larvae from a pyrethroid-susceptible population (ROCK; white panel) and two pyrethroid-resistant populations (CKR; congenic to ROCK, and PR; grey panels). Sodium (Na^+^, **ace)** and potassium (K^+^, **bdf)** ion levels were measured in fourth-instar larvae after rearing in two temperature setpoints (24 and 30°C) and two salinity treatments (freshwater, 0ppt and brackish water, 10 ppt). Data shows mean± sem with individual data points imposed along a half violin plot. Each data point represents an individual larva (n = 9 - 11). Letters indicate significance within groups (p < 0.05).

Hemolymph potassium ion (K^+^) levels are regulated at a constant level by larvae of the pyrethroid-susceptible ROCK population except for the 30°C, 10 ppt treatment, where significant decreases in K^+^ levels occur (Figure 2d; p < 0.05). The ROCK-congenic pyrethroid-resistant CKR strain exhibits increased K^+^ levels when reared in the 30°C, 0 ppt treatment in comparison to all other treatments (Figure 2e; p < 0.05). Larvae of the pyrethroid-resistant PR strain have significantly lower hemolymph K^+^ levels when reared in 24°C, 10ppt and 30°C, 10 ppt treatments (Figure 2f; p < 0.05).

For larvae of the pyrethroid-susceptible LVP strain, hemolymph sodium ion (Na^+^) levels increase with salinity stress at 24°C, 10 ppt and 30°C, 10 ppt, when compared to both 24°C, 0 ppt and 30°C, 0 ppt (Figure S1b; p < 0.01). Na^+^ accumulation is also compounded by heat stress with the dual stressor treatment 30°C, 10 ppt demonstrating significantly higher hemolymph sodium levels than all other treatments (p < 0.05). Hemolymph potassium (K^+^) levels are significantly lower in all treatments (24°C, 10 ppt; 30°C, 0 ppt; 30°C, 10 ppt) when compared to 24°C, 0 ppt (p < 0.01). Hemolymph K^+^ decreases with salinity stress, 24°C, 10 ppt and 30°C, 10 ppt, when compared to 30°C, 0 ppt (Figure S1c; p < 0.01). The depletion in potassium is compounded with dual stressors at 30°C, 10 ppt as hemolymph potassium is significantly lower than the 24°C, 10 ppt treatment (p < 0.01).

### Renal Malpighian tubule fluid secretion and ion transport rates

There were no significant differences in volumes of primary urine production (secretion rate) in the renal Malpighian tubule of pyrethroid-susceptible ROCK larvae and the ROCK-congenic pyrethroid-resistant CKR larvae between all temperature and salinity treatments (Figure 3a,b; p > 0.05). However, the pyrethroid-resistant PR strain has decreased primary urine production when reared at 30°C, 0 ppt when compared to those reared at 24°C, 0 ppt (p = 0.0245), though this difference is not reflected in the other treatment groups (Figure 3c; p > 0.05).

**Figure 3.**
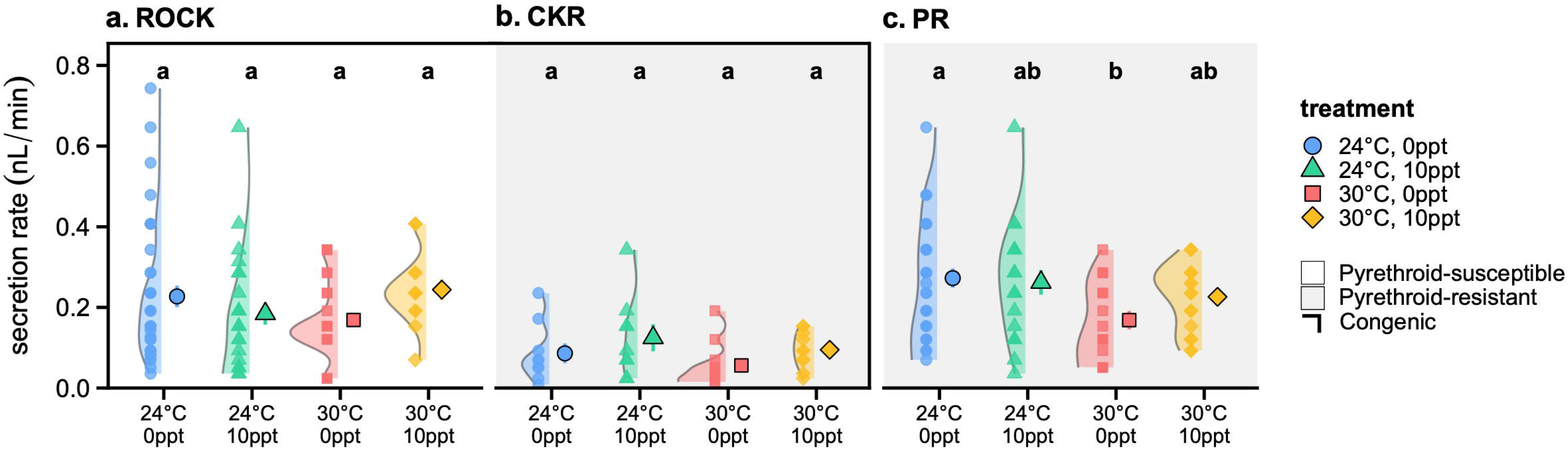
Malpighian tubule secretion rate of *Aedes aegypti* larvae from a pyrethroid-susceptible population (ROCK, white panel) and two pyrethroid-resistant populations (CKR and PR; grey panels). Secretion rate of Malpighian tubules was determined of fourth-instar larvae after rearing in two temperature setpoints (24 and 30°C) and two salinity treatments (freshwater, 0ppt and brackish water, 10 ppt). Data shows mean ± sem with individual data points imposed along a half violin plot. Each data point represents an individual larva (n = 10 - 39). Letters indicate significance within groups (p < 0.05).

In the pyrethroid-susceptible ROCK strain, larvae have significantly higher urine sodium ion levels when reared at 24°C, 10 ppt when compared to larvae reared in all other treatments (Figure 4a; p < 0.05). When reared in freshwater at 30°C, larvae had lower primary urine sodium levels when compared to the control group (24°C, 0 ppt; p = 0.033). There were no significant differences in tubule sodium transport rate in the pyrethroid-susceptible ROCK strain when reared at any combination of the temperature or salinity setpoints (Figure 4b; p > 0.05). There were no significant differences in tubule sodium concentration and transport rate in the ROCK-congenic pyrethroid-resistant CKR strain when reared at any combination of the temperature or salinity setpoints (Figure 4c,d; p > 0.05). The pyrethroid-resistant PR strain had significantly higher sodium ion levels in the primary urine under both salinity stress (24°C, 10 ppt; p = 0.000005) and heat stress (30°C, 0 ppt; p = 0.0174), though this difference was not reflected in the combined stressor treatment (30°C, 10 ppt; p > 0.05; Figure 4e). Similarly, sodium transport rate increased at 24°C, 10 ppt when compared to 24°C, 0 ppt (p = 0.0197), though these differences were not apparent at 30°C (p > 0.05; Figure 4f).

**Figure 4.**
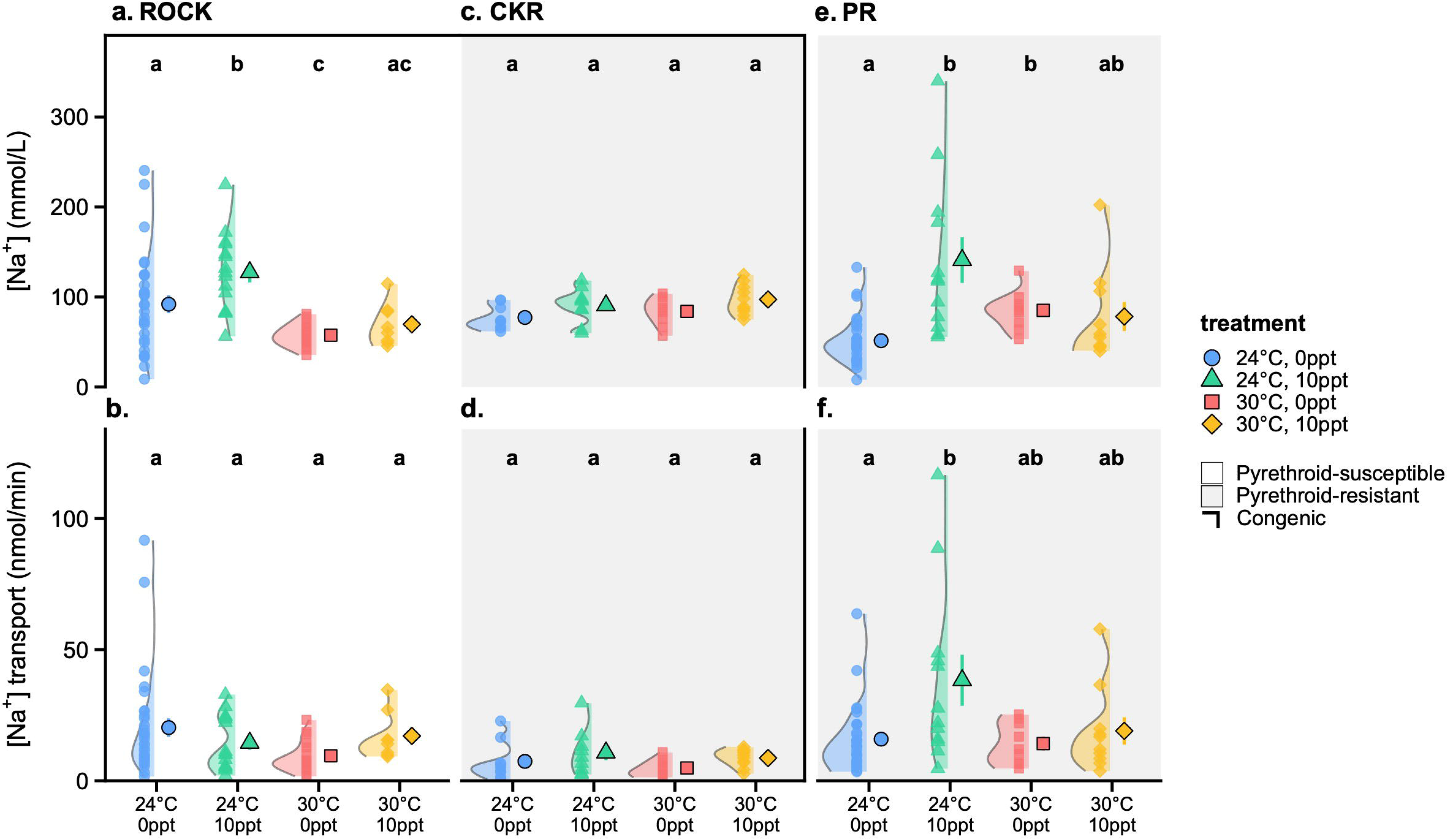
Primary urine Na^+^ concentration **(a, c, e)** and transport rate **(b, d, f)** in Malpighian tubules of *Aedes aegypti* larvae from a pyrethroid-susceptible population (ROCK, white panel) and two pyrethroid-resistant populations (CKR and PR; grey panels). Fourth-instar larvae were reared in two temperature setpoints (24 and 30°C) and two salinity treatments (freshwater, 0ppt and brackish water, 10 ppt). Data shows mean ± sem with individual data points imposed along a half violin plot. Each data point represents an individual larva (n = 10 - 39). Letters indicate significance within groups (p < 0.05).

Potassium ion (K^+^) levels in the primary urine of the pyrethroid-susceptible ROCK strain decreased at 24°C, 10 ppt when compared to all other treatment groups (p < 0.05; Figure 5a). In the ROCK-congenic pyrethroid-resistant strain, CKR, K^+^ levels in the primary urine increased in larvae reared at 30°C, 0 ppt and 30°C, 10 ppt when compared to larvae reared at 24°C (p < 0.05; Figure 5c). There were no significant differences in tubule urine K^+^ levels in the pyrethroid-resistant PR strain when reared at any combination of the temperature or salinity setpoints (p > 0.05; Figure 5e). Tubule K^+^ transport rates did not differ significantly within the pyrethroid-susceptible ROCK strain and the pyrethroid-resistant CKR and PR strains when reared at any combination of temperature or salinity setpoints (p > 0.05; Figure 5b,d,f).

**Figure 5.**
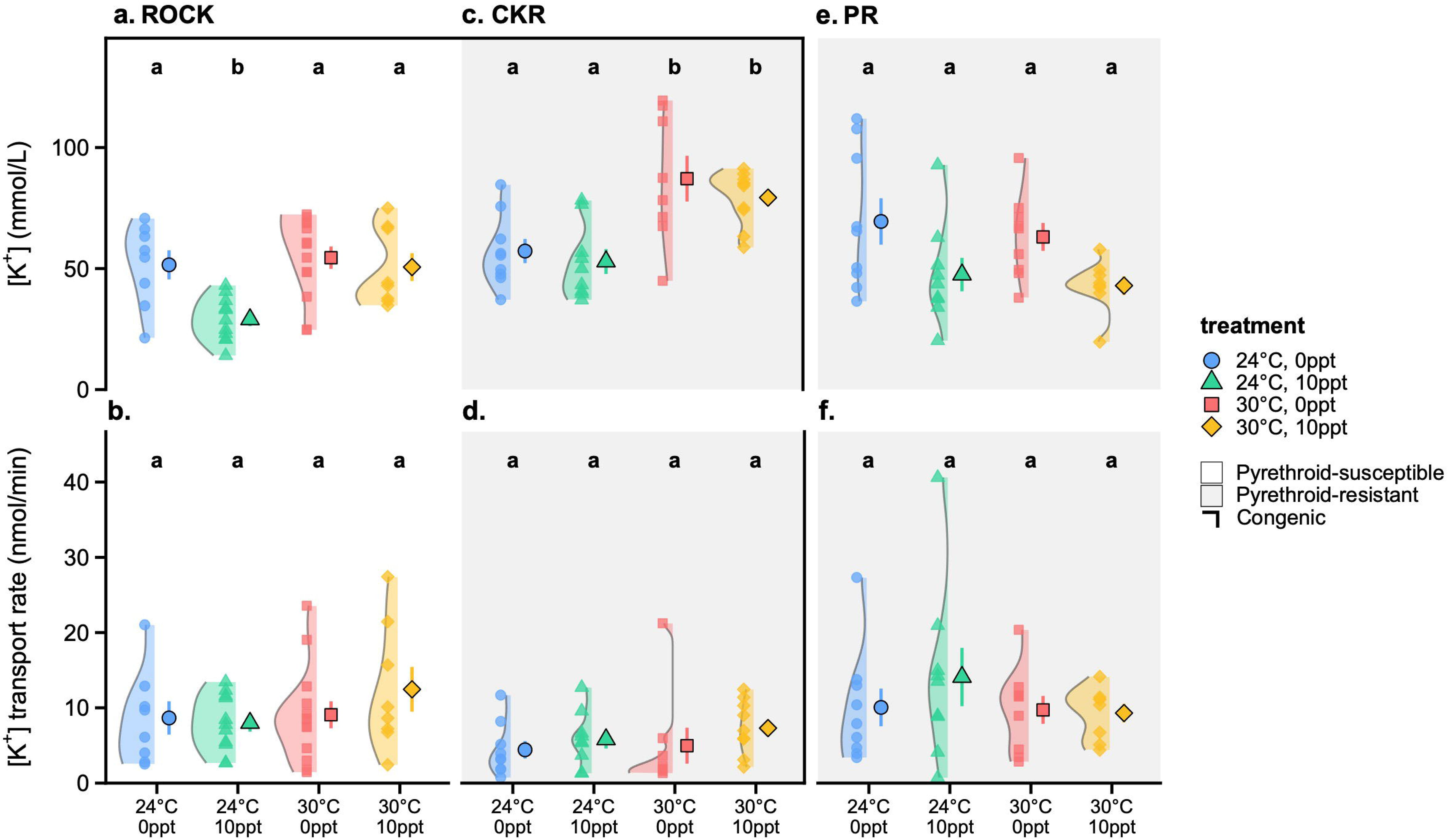
Primary urine K^+^ concentration **(a, c, e)** and transport rate **(b, d,** f) in Malpighian tubules of *Aedes aegypti* larvae from a pyrethroid-susceptible population (ROCK, white panel) and two pyrethroid-resistant populations (CKR and PR; grey panels). Fourth-instar larvae were reared in two temperature setpoints (24 and 30°C) and two salinity treatments (freshwater, 0ppt and brackish water, 10 ppt). Data shows mean ± sem with individual data points imposed along a half violin plot. Each data point represents an individual larva (n = 8 - 31). Letters indicate significance within groups (p < 0.05).

For larvae of the pyrethroid-susceptible LVP strain, renal tubule secretion rates increase with dual heat and salinity stress, 30°C, 10 ppt, when compared to 24°C, 0 ppt (p = 0.0068) and 30°C, 0 ppt (p = 0.0396), though this is not significantly different when compared to 24°C, 10 ppt (Figure S1d; p > 0.05). Primary urine sodium levels increased with salinity stress at 24°C, 10 ppt and 30°C, 10 ppt, when compared to both 24°C, 0 ppt and 30°C, 0 ppt (Figure S1e; p < 0.01). Sodium transport rate follows a similar pattern with an increase in transport at 24°C, 10 ppt and 30°C, 10 ppt, when compared to both 24°C, 0 ppt and 30°C, 0 ppt (Figure S1f; p < 0.01). Primary urine potassium levels and transport rate remain consistent across treatments (Figure S1g, h; p > 0.05).

## Discussion

### Overview

Previous research revealed significant enhancements in thermal tolerances of permethrin-resistant *Ae. aegypti* larvae (Vergel strain, knockdown (*kdr)* resistance) following an acute heat stress event. However, significant developmental delays occurred with high salinity stress in Vergel-resistant larvae compared to their Vergel-susceptible counterparts (Amer et al., 2021). We extend this important research by mechanistically describing the interactive impacts of heat and salinity stress on the water balance physiology of insecticide-susceptible and insecticide-resistant strains of *Aedes aegypti*. The objectives of our experimental framework were threefold: (1) comparison of the congenic ROCK and CKR strains allowed us to examine changes in ionic and osmotic regulation directly attributable to insecticide resistance, (2) comparison of the PR and CKR strains highlighted physiological effects between strains with resistance that manifests via a *kdr* mutation in voltage-gated sodium channels and increased CYP450 activity, and (3) comparison of widely used susceptible ROCK and LVP laboratory strains revealed fundamental inter-strain differences in water regulation and responses to stressors.

### Dual heat and salinity stress shift total water levels for the insecticide-resistant strains

Larvae of the pyrethroid-susceptible ROCK strain retain ∼92% of their mass as water in control rearing conditions, similarly to what is found in the plethora of literature detailing water balance physiology of dipteran fly larvae (Jonusaite et al., 2011; Misyura et al., 2017; Durant and Donini, 2019; Reinsborough and Donini, 2025). Conversely, the larvae of pyrethroid-resistant populations have lower water contents when reared in control laboratory conditions—approximately 86% water for the ROCK-congenic CKR strain and 69% for the PR strain. This reduction in total body water content for pyrethroid-resistant mosquitoes parallels what was found in newly emerged adult females, and it was posited that this could be due to reduced glycogen storage and associated water (Amer et al., 2021). Enhanced glycogen metabolism does indeed occur in insects upon acute starvation and dehydration stress—a single glycogen molecule is stored with three times its weight in water—as a source of metabolically liberated water (Marron et al., 2003; Kalra and Gefen, 2012; Bailey et al., 2024). Of course, larvae have access to unlimited water via their environment, and tissue glycogen levels have not been measured in larval strains used in the present study.

Importantly, we must consider that a decrease in total body water in aquatic larvae is an adaptive trait. Water is gained and lost primarily via the integument, and insecticide resistance is associated with cuticle thickening in both larval and adult mosquitoes (Wood et al., 2010; Balabanidou et al., 2016; Yahouédo et al., 2017; Lucchesi et al., 2022; Samal and Kumar, 2021). In freshwater, aquatic larvae face continual osmotic water gain that might explain their high water content. A thicker, less permeable integument to water because of cuticular resistance may reduce the water potential for influx. This would render water homeostasis much more efficient in the dilute freshwater milieu. Across all temperature and salinity treatments, the insecticide-susceptible ROCK strain tightly regulates total body water to a constant level. On the other hand, larvae of both pyrethroid-resistant strains demonstrate significant osmotic shifts with exposure to combined heat and salinity treatments.

Despite their low body water content to begin with, larvae of the PR strain increase total water when reared in combined heat and salinity treatments. We posit a few physiological and behavioral adjustments that could explain the observed increase in water content with salinity and heat stress. One possible route for an increase in body water is through changes in the cuticle, the primary interface between the insect and its environment, which is remodelled by heat, salinity, and drought (Gibbs, 2002; Ramasamy et al., 2021; Su et al., 2026). In terrestrial insects, cuticular permeability to water can be reduced, leading to less evaporative water loss, through the addition of many long and saturated CHCs (Gibbs and Pomonis, 1995). For aquatic mosquito larvae, high external salt poses a similar desiccation stress as living in air, with the potential for continual water loss to the saline aquatic environment. Indeed, external Na^+^ and Cl^-^ concentrations in 10 ppt (or 10 g/L sea salt) water exceed hemolymph Na^+^ (∼135 mM external vs ∼93 mM in hemolymph) and Cl^-^ (∼156 mM external vs ∼80 mM in hemolymph) (Donini and O’Donnell, 2005; Donini et al., 2006; Misyura et al., 2017). Obligate-freshwater mosquito larvae are restricted to media more dilute than their normal hemolymph level because they are configured with ion transport mechanisms oriented towards the hemolymph, and not out of it. Like their terrestrial cousins, cuticular thickening is demonstrated in aquatic insect larvae that are either resistant to insecticides (Samal and Kumar, 2021) or are saline-tolerant (Nicolson and Leader, 1974). Among mosquitoes, the larvae of some pyrethroid-resistant strains have an enhanced thermal tolerance to acute heat stress (Amer et al., 2021). Together, this information could underlie our findings of the increase in body water content in the resistant PR strain exposed to combined thermal and salinity stressors, because a thicker (or less permeable cuticle) can limit water loss across the integument in saline media. Though this may explain a reduction in water loss with salinity stress, there are multiple other routes that could increase total body water of larvae. For example, modulation of drinking rates in saline media that affects the gain of water by osmosis across the gut (Bradley and Phillips, 1977), or changes in the ion transport activities and fluid secretion properties of the renal and extra-renal organs (Bradley, 1987). Nonetheless, higher water content of larvae may signify a loss of water balance in the PR strain when reared under dual stressors. *kdr* mutants, such as that of the PR strain, carry energy-related fitness costs (Brito et al., 2013). Therefore, elevated total body water content in the PR strain may be reflective of a loss of regulation or increased energy burden of maintaining water and ion balance rather than successful compensation.

For the CKR strain, combined salinity and heat stress affect total larval water content in a manner like the PR strain in that there is an increase. This is probably due to similar explanations associated with increased cuticle thickness to combat heat and salinity-mediated desiccation stress, as outlined before for the PR strain. One notable difference is that these dual stressors have differential impacts on CKR larvae that are dependent on their mass. Specifically, smaller CKR larvae contain significantly higher body water than larger CKR larvae when reared in combined salinity and heat stress. With the metabolic route of resistance, it is not surprising to see the changes in body water content be affected by the interaction of treatment and larval mass. Metabolism does not scale proportionally with body size; so mass-specific metabolic rate is higher in smaller animals (Kleiber, 1947; Norin and Gamperl, 2018). Smaller animals also have higher surface-to-volume ratios, increasing cuticular water exchange per unit mass (Sinclair et al., 2024). Small larvae may therefore be more sensitive to water imbalance through passive water gain or ion loss across the gut and integument. An examination of water compartmentalization in the larvae— specifically, whether water is partitioned similarly between intracellular and extracellular spaces across treatments—would provide valuable insight into control mechanisms for efficient water regulation across the body surface. Overall, our findings suggest that pyrethroid resistance is associated with significant adjustments in the systemic water balance of *Ae. aegypti* larvae with multi-stress (ROCK vs CKR) that we cannot conclude as being adaptive or maladaptive, and different insecticide-resistant strains appear to lead to different effects on total body water of larvae (CKR vs PR).

### Inter-strain variability between pyrethroid-susceptible ROCK and LVP

The pyrethroid-susceptible ROCK and LVP strains are fundamentally different in endpoints related to water balance measured in the present study, including larval body water content in control rearing conditions (92% for ROCK vs 86% for LVP) and their responses to temperature stress that did not impact ROCK larvae but caused a significant decrease in body water for LVP larvae. These results indicate that the LVP strain was more sensitive to salinity than the ROCK strain. Broadly, our findings highlight the need for caution when generalizing strain-specific physiological phenomena of osmotic and ionic balance across a species.

### A different set point for hemolymph potassium upon thermal and salinity stress for all strains

Alterations in hemolymph ion levels usually accompany changes in total body water, and we indeed observe this effect for all strains across salinity and temperature treatments. Broadly, this manifests as adjustments to circulating levels of free K^+^ rather than Na^+^. Though hemolymph sodium has shifted in pyrethroid-resistant strains, the individual effects of heat and salinity present differently than their interaction. Consistent with the tight regulation of total body water content for pyrethroid-susceptible ROCK larvae, hemolymph Na^+^ in the pyrethroid-susceptible ROCK strain was regulated to constant levels across treatments. In larvae of the pyrethroid-susceptible LVP strain, however, significant accumulation of hemolymph Na^+^ occurs with salinity stress irrespective of temperature in this study. The latter phenomenon is common for larvae of pyrethroid-susceptible laboratory strains of *Ae. aegypti* mosquitoes and other aquatic dipteran fly larvae upon brackish water exposure (Donini et al., 2007, 2006; Jonusaite et al., 2011; Farrell et al., 2024; Reinsborough and Donini, 2025). Therefore, the ability of ROCK larvae to tightly regulate hemolymph Na^+^ under salinity stress is rather unique and reinforces the notion that strains of the same species could exhibit remarkably different responses to environmental stress. For example, natural brackish-water-inhabiting populations of *Aedes aegypti* have higher salinity tolerance compared to nearby freshwater-inhabiting populations (Ramasamy et al., 2014) and have probably been selected for functional traits that confer a robust osmoregulatory network under external salinity stress. Field populations from climatically different sites also differ in thermal tolerance (Dennington et al., 2024).

The pyrethroid-resistant PR strain has increased hemolymph Na^+^ that appears to be an effect of salinity, but only at high temperature. Despite increased body water under combined salinity and temperature (30°C, 10ppt) stress, larvae of the PR strain have a lower baseline water content to begin with. Therefore, the observed increase in body water may only slightly buffer against the salt load from the environment, leading to the elevated hemolymph Na^+^ measured here. The opposite effect is seen for the CKR strain: hemolymph Na^+^ is significantly lower with combined heat and salinity stress when compared to these stressors individually, probably via an increase in body water content. We wonder if cross-tolerance mechanisms between thermal and salinity stress (30 °C, 10ppt) are at play in these CKR larvae (Elnitsky et al., 2009; Everatt et al., 2013; Lee and Denlinger, 2015; Denny and Dowd, 2022), since hemolymph Na^+^ levels return to near control levels when the individual stressors are combined. Genetic and functional overlap exists in the stress response of aquatic animals to heat and salinity stress, for example, through upregulation of heat shock proteins that function to stabilize proteins during both hyperosmotic (salinity) stress and heat stress (Schoville et al., 2012; Kelly et al., 2016). Nonetheless, the elevated water content in these larvae reared in high temperature and salinity demonstrates a potential to buffer the interaction by increasing hemolymph volume and thereby decreasing circulating Na^+^ levels, and the mechanistic drivers of this response warrant future investigation.

A peculiar outcome of salinity and temperature stress treatments is the modulation of hemolymph K^+^ levels of larvae—an increase for some strains and treatments, and vice versa—with limited evidence from other animals in published literature of its significance. Acute high salinity stress (<5-hour exposure time) of *Ae. aegypti* larvae led to significant increases in hemolymph Na^+^ and Cl^-^, and a significant decrease in hemolymph K^+^ that returned to normal within hours (Donini et al., 2006; Farrell et al., 2024). In our chronic (∼7-day) stress treatments, a decline in hemolymph K^+^ occurred in the insecticide-susceptible ROCK strain when exposed to the dual stressors, and also for the PR and LVP strains with salinity stress regardless of temperature. In contrast, larvae of the CKR strain show K^+^ accumulation in the hemolymph with heat stress. There is much evidence that cell heat injury caused by high temperatures leads to hyperkalemia (O’Sullivan et al., 2017). Interestingly, similarly to hemolymph Na^+^ for this strain, the observed K^+^ increase with heat stress is alleviated in the combined salinity and heat stress treatments. We defer to our previous rationalization that salinity-induced heat tolerance is beneficial for ionic balance here.

Being the predominant intracellular cation that plays a fundamental role in maintaining the membrane potential and in cellular excitability, shifts in K^+^ homeostasis likely signify changes in transmembrane gradients. At the other end of the thermometer of our study, dysregulation of K^+^ with cold stress in flies is the root of a cascade of negative effects that lead to cell death (MacMillan et al., 2015, 2017). Therefore, decreasing hemolymph K^+^ levels may be necessary under heat and salinity stress to increase intracellular membrane potentials in cells that would drive the electrodiffusion of other ions, like Na^+^. Because the transmembrane gradient depends on both the intracellular and extracellular environment, adjustments to intracellular K^+^ may also affect this hypothesis (Helou et al., 2024), and should be a focus of future studies that extend this research.

### Primary urine production does not explain systemic changes to ions and water

Systemic ion and water levels in insects are tightly regulated to within an impressively narrow range. Because there is little to no blood pressure in the insect circulatory system, active transport of ions and subsequent passive flow of water, rather than filtration, is how primary urine is produced (Ramsay, 1950, 1954; Bradley, 1987). Downstream of the integument, water loss or gain, and changes in hemolymph ionic composition can therefore be largely determined by the function of the renal system (Clements, 1992). The tubules produce a primary urine that is iso-osmotic to the blood and later modified by the rectum (Phillips, 1981; Clements, 1992). Changes in primary urine production and transport rate of key ions that drive transepithelial fluid secretion, like K^+^, can therefore provide insight into compensatory mechanisms via urine output to combat systemic ionic and osmotic disturbances from high temperature and high salinity stressors.

Fluid secretion rates by the renal Malpighian tubules are similar across all treatment and control groups of larvae from the insecticide-susceptible ROCK strain and the insecticide-resistant congenic CKR strain. This also means there are no changes in the transport rate of these ions; at least in the primary urine, there is no excess or deficit of Na^+^ or K^+^ transport compared to control levels. The pyrethroid-resistant PR strain increases sodium transport at 24°C, 10 ppt. We posit that this increase in transport is a compensatory mechanism for the increased external salinity, because mean larval hemolymph Na^+^ does not increase in these larvae. The pyrethroid-susceptible LVP larvae appear to partially combat elevated hemolymph Na^+^ levels under high salinity stress by voiding it in the primary urine through significantly increased primary urine secretion that contains significantly higher Na^+^ levels. Saline-tolerant *Aedes taeniorhynchus* larvae show a similar trend— increasing Na^+^ transport across the renal tubules to maintain hemolymph Na^+^ levels (Donini et al., 2006). However, the Malpighian tubules of obligate-freshwater species like *Ae. aegypti*, at least, produce a primary urine that is strictly isosmotic to the hemolymph, and it is most likely that other organs are necessary to maintain salt and water balance. As urine is passed from the tubules to the rectum of the hindgut, it is further modified to meet the osmotic and ionic needs of a larva. The rectum is osmotically tight and fairly malleable in its ion-transporting function and probably adjusts ion reabsorption accordingly (Jonusaite et al., 2013). Of course, this requires thorough examination. Anterior to the renal and excretory systems, osmotic equilibrium with fluid entering the larval alimentary canal via the mouth occurs across the midgut epithelium. Therefore, we speculate on the possibility that distinct physiological adjustments take place in this organ of larvae across susceptible and resistant strains that would account for different responses to salinity and temperature stress.

## Conclusion

It is no coincidence that precipitation, relative humidity, and temperature are the most significant environmental factors in models of mosquito (and mosquito-borne disease) abundances and distributions, particularly in the context of climate change (Ramasamy and Surendran, 2012; Franklinos et al., 2019). The life history strategies of mosquitoes make them remarkably well suited for coping with intrinsic and extrinsic challenges to systemic water balance. Despite this, there is a paucity of information on the underlying mechanisms that govern mosquito water balance physiology integral to their success in challenging environmental contexts. The terrestrial adult faces continual desiccation stress via respiratory spiracles and the cuticle, and a female is equipped to handle massive salt and water loads following a bloodmeal. The larvae develop in stagnant aquatic reservoirs that vary tremendously in water chemistry (i.e., ionic composition and pH), and they are equipped to contend with the opposite challenge to the imago—an osmotic gradient for water gain from the environment. In fact, mosquito larvae exhibit some of the most impressive phenotypic plasticity in ion regulatory mechanisms among stenohaline freshwater organisms. Larvae can develop in waters with pH ranges between 4 and 11, and can be acclimated to extreme pH ranges of 3 and 12, while tightly regulating hemolymph pH to less than a 0.1-unit change (Clark et al., 2004a, 2007). Importantly, the obligate-freshwater larvae can develop in media with ionic (i.e., Na^+^, Cl^-^, K^+^) levels that far exceed the ion concentrations in their hemolymph, and their tolerances to high external salt loads can rapidly increase over just a few generations of rearing in brackish water (Clark et al., 2004b; Ramasamy et al., 2014).

Consequently, disease-vector mosquitoes have evaded predation, competition, and insecticide application in the urban world by translocating their obligate freshwater pre-imaginal development to brackish habitats in a warming world. This has compounding implications for insecticide resistance since larvae that grow in saline water emerge as adults with thicker cuticles that are a barrier to insecticide effects, and coastal brackish habitats are not targets of vector control programs. This study allowed us to determine the impacts heat and salinity stress on water balance physiology within pyrethroid-resistant and susceptible strains. Here we leverage the congenic pyrethroid-susceptible ROCK and pyrethroid-resistant CKR strain and control for genetic background when highlighting differences in water balance physiology across treatments. With both pyrethroid-resistant PR and CKR strains we examine changes in osmoregulation attributable to insecticide resistance, via a *kdr* mutation and metabolic resistance pathways. With added investigation into the pyrethroid-susceptible LVP strain, we highlight inter-strain variability to systemic water balance.

## Acknowledgments

The following reagent was provided by Centers for Disease Control and Prevention for distribution by BEI Resources, NIAID, NIH: Aedes aegypti, Strain Puerto Rico, Eggs, NR-48830. The following reagent was obtained through BEI Resources, NIAID, NIH: *Aedes aegypti*, Strain CKR, NR-59592.

