## Supplemental File for "Examination of trade-offs in water balance physiology of insecticide-resistant mosquitoes with heat and salinity stressors"

### Supplementary Methods

#### *Rearing and measurements of physiological endpoints for LVP strain*

The additional pyrethroid-susceptible laboratory population, the Liverpool (LVP) strain of *Aedes aegypti* (obtained from a laboratory colony, A. Durant University of Washington), was reared in the same laboratory conditions as described in the general methods. Physiological endpoints (body water content, hemolymph ion concentrations, and renal tubule assays were measured using the same protocols (Fig. S1).

#### *Statistical analyses for LVP strain*

All analyses were performed in R (v. 4.5.1). Linear regression was used to quantify the effects of treatment (temperature and salinity stress) on body water composition of pyrethroid-susceptible Liverpool larvae. Log-transformed dry weight served as the response, with log-transformed wet weight, treatment, and their interaction as predictor variables. The model was fitted in R using the *lm* function (Figure S1a; Table S9).

The remaining analyses (hemolymph ion concentrations, tubule secretion rates, ion concentrations, and transport rates; Figures S1b-g) were analyzed using a two-way ANOVA. Model assumptions were evaluated with normality assessed using a Shapiro-Wilk test and homogeneity assessed using Levene’s test. When assumptions were violated, log-transformations were applied. A two-way ANOVA was used when assumptions were satisfied. When no transformation met both assumptions, data were analyzed using a non-parametric method that allows for the testing of interactions: the Aligned Rank Transformation (ART) ANOVA. Post-hoc pairwise comparisons among treatments were performed using Tukey-adjusted estimated marginal means (*emmeans*) for the ANOVAs, and ART-C contrasts with Tukey adjustment for ART models. Results are presented as untransformed data. All statistical outputs are presented in Tables S10-16.

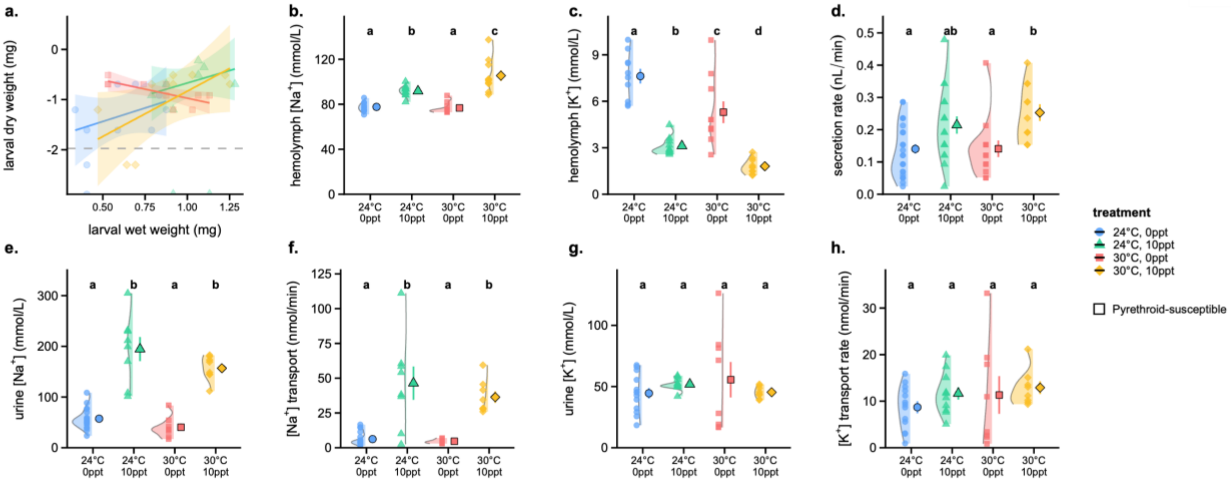


**Figure S1.** Thermal and salinity effects on water and ion balance in the pyrethroid-susceptible *Aedes aegypti* Liverpool strain. Fourth instar larvae were reared in two temperature setpoints (24 and 30°C) and two salinity treatments (freshwater, 0ppt and brackish water, 10 ppt). **(a)** The relationship between larval wet weight versus larval dry weight of *Aedes aegypti* and the influence of thermal and salinity stress. Individual data points are superimposed along fitted linear model regressions. **(b)** Larval hemolymph sodium and **(c)** potassium concentrations. **(d)** Larval Malpighian tubule secretion rate **(e)** Primary urine $Na^+$ concentration **(f)** and $Na^+$ transport rate in larval Malpighian tubules. **(g)** Primary urine $K^+$ concentration **(h)** and $K^+$ transport rate in larval Malpighian tubules. **(b-h)** Data shows mean ± sem with individual data points imposed along a half violin plot. Each data point represents an individual larva (n = 8 - 31). Letters indicate significance within groups ($p < 0.05$).
